# Deciphering gene co-expression regulatory networks in skeletal muscle of pig breeds with different intramuscular fat content

**DOI:** 10.64898/2026.12.24.776607

**Authors:** Chu Zhang, Jin Wang, Yunpeng Li, Chenlong Wang, Linna Shen, Wenwen Wang, Hui Tang, Yongqing Zeng, Wei Chen

## Abstract

**Background:** Chinese indigenous Laiwu (LW) pigs are distinguished most strikingly from commercial imported Duroc (DU) pigs by their considerably higher intramuscular fat (IMF) content. This elevated IMF gives pork premium eating qualities—rich flavor, greater tenderness, and improved juiciness—that are highly prized as economic attributes. In the present study, whole-transcriptome sequencing was conducted to dissect the multilayer transcriptional regulatory basis underlying the large difference in intramuscular lipid deposition between the two breeds.

**Results:** A total of 6,913 differentially expressed (DE) mRNAs, 63 DE lncRNAs and 148 DE miRNAs were identified. These three classes of transcripts were jointly enriched in lipid metabolism and mTOR/AMPK/insulin signaling pathways, while showing functional divergence. Weighted gene co-expression network analysis (WGCNA) yielded 26 co-expression modules, 19 of which were significantly correlated with pig breed (*P*<0.05). Among them, MEred, MEblue and MEyellow were strongly positively correlated with the genetic background of high-IMF LW pigs. Given the pronounced inter-breed difference in IMF content, genes within these breed-associated modules are promising candidates governing IMF deposition. Highly connected core mRNAs were screened to construct a local regulatory subnetwork containing 29 key genes. Two high-confidence ceRNA regulatory axes were identified: MSTRG.17683 – ssc-miR-331-3p/ssc-miR-361-5p – *ARL1* and MSTRG.6533 – ssc-miR-532-5p–*EHD1*/*VPS28*.

**Conclusions:** The core non-coding RNAs and hub genes identified here may serve as candidate molecules for marker-assisted selection targeting IMF, providing theoretical support for the utilization of indigenous pig germplasm and the precise improvement of pork quality.

## Introduction

Pork is the most consumed meat in China, accounting for a major share of total meat consumption. Intramuscular fat (IMF) directly determines pork tenderness, juiciness, and flavor development. The accumulation level and composition of lipids, including triglycerides and phospholipids, in muscle are core indicators for assessing the sensory quality and nutritional value of pork [1]. IMF deposition is coordinately balanced and regulated by a series of physiological processes, including fatty acid synthesis, circulating lipid uptake, muscle preadipocyte differentiation, and lipolysis and oxidation [2]. An in-depth understanding of its genetic and molecular regulatory mechanisms is of great practical value for targeted improvement of pork meat-quality traits.

Non-coding RNAs, such as lncRNAs and miRNAs, regulate the expression of protein-coding genes at the post-transcriptional level. The competing endogenous RNA (ceRNA) regulatory model illustrates how lncRNAs function as molecular sponges to sequester miRNAs, thereby alleviating the repression of target genes. Constructing ceRNA networks by integrating multiple transcript types [3] facilitates the systematic dissection of the complex regulatory pathways underlying IMF deposition. Existing experimental evidence have confirmed that multiple miRNAs and lncRNAs can positively or negatively regulate adipogenesis.

To date, transcriptomic research on porcine IMF has been restricted to within-breed comparisons between high- and low-IMF individuals, while integrated multi-transcriptome analyses across breeds—particularly between indigenous, high-fat local pigs and lean commercial pigs—remain limited. The Laiwu (LW) pig, a representative fat-type indigenous Chinese breed, is notable for its remarkable IMF accumulation in skeletal muscle [4,5], in stark contrast to the Duroc (DU), a mainstream lean commercial breed with an inherently low-IMF phenotype [6,7]. This pronounced phenotypic contrast establishes the two breeds as ideal control materials for studying intramuscular adipogenic differentiation. Therefore, the present study aimed to identify the key genes and their co-expression regulatory networks associated with intramuscular lipid deposition in pigs.

## Materials and Methods

### Experimental animals

Eight LW and eight DU pigs were selected and reared under identical feeding and dietary conditions. Upon reaching a body weight of 120 kg, all pigs were slaughtered, after which mid-segments of the *longissimus dorsi* muscle were collected, snap-frozen in liquid nitrogen, and stored at −80 °C for RNA extraction. IMF content was measured for each pig using Soxhlet extraction.

### RNA library construction and high-throughput sequencing

Total RNA extraction, construction of strand-specific mRNA/lncRNA libraries and small-RNA libraries, and Illumina PE150 sequencing were performed. Briefly, total RNA was isolated from muscle using TRIzol reagent. RNA integrity was assessed with an Agilent 2100 Bioanalyzer. All samples had RNA integrity number (RIN) values greater than 8.0, meeting the sequencing requirements. Qualified RNA samples were then used for library preparation and sequencing.

### Alignment, Assembly, and Quantification of Sequencing Data

Raw FASTQ reads were quality-filtered by fastp (v0.12.4) [8], with reads containing ambiguous N bases and low-quality reads (per-base quality Q < 20) discarded. Sequencing quality before and after filtering was evaluated with FastQC (v0.11.9). The pig reference genome *Sus scrofa* 11.1 and its annotation file *Sus_scrofa.Sscrofa* 11.1.115 were downloaded from Ensembl Release 115. Genome indexes were built and clean reads were mapped using HISAT2 (v2.2.1) [9]. SAM files were then sorted and converted to BAM files using Samtools (v1.15) [10]. Raw read counts for individual genes were computed with HTseq (v2.0.1) [11].

Transcript assembly was performed for each sample individually with StringTie (v2.2.1) [12]. Subsequently, StringTie merge was applied to integrate the assembled transcripts across all 16 samples, yielding a global non-redundant GTF annotation file that served as the reference for downstream lncRNA identification and expression normalization.

### Analysis of miRNA sequencing data

Mature and precursor miRNA sequences were retrieved from miRBase (v22.1) [13]. Read mapping, miRNA identification and expression quantification of small-RNA data were performed using miRDeep2 (v0.1.3) [14]. Subsequently, an miRNA expression matrix was generated for each sample to facilitate downstream differential-expression screening and target prediction.

### Analysis of lncRNA sequencing data

Candidate lncRNAs were hierarchically filtered against the merged global transcript annotation. (1) Basic filtering: transcripts were required to be > 200 nt in length and to contain at least two exons. (2) Combined coding-potential assessment: coding capacity was evaluated in parallel with CPC2 [15], CPAT [16] and PLEK [17], protein-domain searches against the Pfam were conducted using HMMER3[18]. Transcripts predicted to be non-coding by all three tools and lacking significant hits to known protein domains were defined as target lncRNAs.

### Identification of DE mRNAs, lncRNAs, and miRNAs

Differential-expression analysis of mRNAs, lncRNAs, and miRNAs was conducted on raw count matrices using the edgeR package (v4.6.3) [19] in R, comparing *longissimus dorsi* samples between high-IMF LW group and low-IMF DU group. DE RNAs were defined by three uniform criteria: (1) expression > 10 in at least half of the samples per group; (2) adjusted false-discovery rate (FDR, *P*adj) < 0.05; (3) |log (fold change)| > 1. Transcripts meeting all three criteria were designated as DE RNAs.

### Principal Component Analysis (PCA)

Differential-expression matrices for mRNAs, lncRNAs and miRNAs were extracted separately. Hierarchical-clustering heatmaps and volcano plots were generated in RStudio using heatmap package and ggplot2, respectively, to visualize global expression divergence between the two groups. PCA was further performed on the rlog-transformed mRNA expression matrix (median-of-ratios normalization, blind = FALSE) using the low-expression-filtered mRNA expression matrix, and PCA scatter plots were generated to assess group separation and intra-sample reproducibility.

### Target Genes Prediction of DE miRNAs

Target genes of DE miRNAs were predicted by combining RNAhybrid and miRanda, applying unified thresholds of miRanda combined score ≥ 130 and minimum free energy ≤ −25 kcal. Targets predicted by both tools were intersected to define reliable target-gene sets, which were further intersected with DE coding genes to obtain high-confidence DE miRNAs-DE genes targeting pairs.

### Target genes Screening for DE lncRNAs

To identify potential target genes of DE lncRNAs, *cis*- and *trans*-regulatory predictions were conducted based on genomic positional information and expression profiles. For *cis*-target prediction, all protein-coding genes located within ±100 kb upstream and downstream of each DE lncRNAs locus were extracted using BEDTools (v2.30.0). To refine these positional candidates, Pearson correlation coefficients between each DE lncRNAs and its neighboring mRNAs were calculated across all 16 samples, and only pairs with significant positive correlation (r > 0.8, *P* < 0.05) were retained as high-confidence *cis*-regulatory pairs.

For *trans*-target prediction, since the ceRNA hypothesis posits that *trans*-regulation is mediated by shared miRNA response elements (MREs) rather than by direct RNA-RNA hybridization between lncRNA and mRNA, expression-correlation analysis was employed in place of sequence-complementarity algorithms. Specifically, Pearson correlation coefficients were calculated between each DE lncRNA and genome-wide DE mRNAs. Given the limited sample size (n = 16), a stringent threshold of |*r*| > 0.85 and *P* < 0.05 was applied to define robust *trans* lncRNA-mRNA pairs and to minimize false-positive associations.

To further verify the miRNA dependence of these *trans*-regulatory relationships, the identified lncRNA-mRNA pairs were intersected with the previously predicted DE miRNA target datasets. Only lncRNA-miRNA-mRNA triads that met both the correlation criteria (lncRNA-miRNA *r* < −0.85, miRNA-mRNA *r* < −0.85, lncRNA-mRNA r > 0.85) and binding-energy cut-offs were retained for final ceRNA network construction.

### Prediction of Binding Sites between DE lncRNAs and DE miRNAs

miRNA-binding sites on DE lncRNAs sequences were predicted using RNAhybrid [20]. The predicted interacting miRNAs were intersected with the DE miRNA dataset to obtain DE lncRNA-DE miRNA competing-endogenous-RNA pairs.

### Functional Enrichment Analysis

Gene Ontology (GO) annotation and KEGG pathway-enrichment analyses were performed on three gene sets: DE mRNAs, target genes of DE miRNAs, and *cis*-target genes of DE lncRNAs. Gene IDs were submitted to the DAVID online database [21] for enrichment analysis. Terms with *P* < 0.05 and adjusted *q*-value < 0.05 were considered significantly enriched. Bubble charts were generated to visualize the enriched pathways for each gene set.

### Weighted Gene Co-expression Network Analysis (WGCNA)

Co-expression-network construction was performed using the WGCNA R package with transcript-expression matrices normalized by log (TPM + 1). Although three independent co-expression networks were originally planned based on DE mRNAs, all annotated lncRNAs, and all annotated miRNAs, respectively, the number of reliably quantified lncRNAs and miRNAs was insufficient to meet the data requirement for stable scale-free-topology networks. Therefore, complete WGCNA was performed only on 13,976 mRNA transcripts.

A scale-free topology fit index (scale-free R² > 0.8) served as the criterion for network-construction, with soft-thresholding power values iteratively scanned from 1 to 30. Nevertheless, constrained by the limited sample size (n = 16) and the large number of transcripts, the maximum achievable scale-free R² reached only 0.778 at power 28, marginally falling short of the preset threshold. Considering that this value approximated the conventional cut-off and that the average gene connectivity remained stable, the criterion was adjusted to R² > 0.75, and power 28 was accordingly selected for network construction. mRNA co-expression modules were subsequently identified by means of the dynamic tree-cutting algorithm. Pearson correlation coefficients were calculated between module eigengenes and binary breed grouping variable (LW vs DU). Modules exhibiting a significant association with breed grouping (*P* < 0.05) were subsequently retained for further analysis.

### Integrated Screening and Construction of ceRNA Regulatory Networks

To quantify the strength of potential regulatory relationships among the three RNA classes, pairwise Pearson correlation coefficients for lncRNA-miRNA, miRNA-mRNA and lncRNA-mRNA pairs were calculated from normalized expression profiles across all samples, applying the correlation thresholds described above. Of note, the lncRNAs and miRNAs used for correlation calculation were screened by combining WGCNA results and differentially expressed lncRNAs and miRNAs, while the mRNAs represented the intersection between lncRNA-miRNA predicted target genes and differentially expressed mRNAs. The resulting correlation matrix provided a quantitative reference for candidate-molecule screening in the subsequent ceRNA network.

### Statistical analysis

Statistical analysis was performed using SPSS 27.0 software. Differences in IMF content between LW and DU pigs were analyzed using Welch’s t-test. Data are presented as mean ± standard error (SE). Statistical significance was predefined as \*\*\**P*<0.001.

## Results

### Phenotypic difference in IMF content

To evaluate the difference in fat deposition between the two breeds, the IMF content was determined. The IMF content was significantly higher in LW pigs (7.99 ± 0.58 %), than in DU pigs (4.55 ± 0.11 %) (Figure 1). These findings demonstrated that LW pigs exhibited markedly greater IMF content than DU pigs, thereby providing a phenotypic basis for the subsequent transcriptomic comparison.

**Figure 1.**
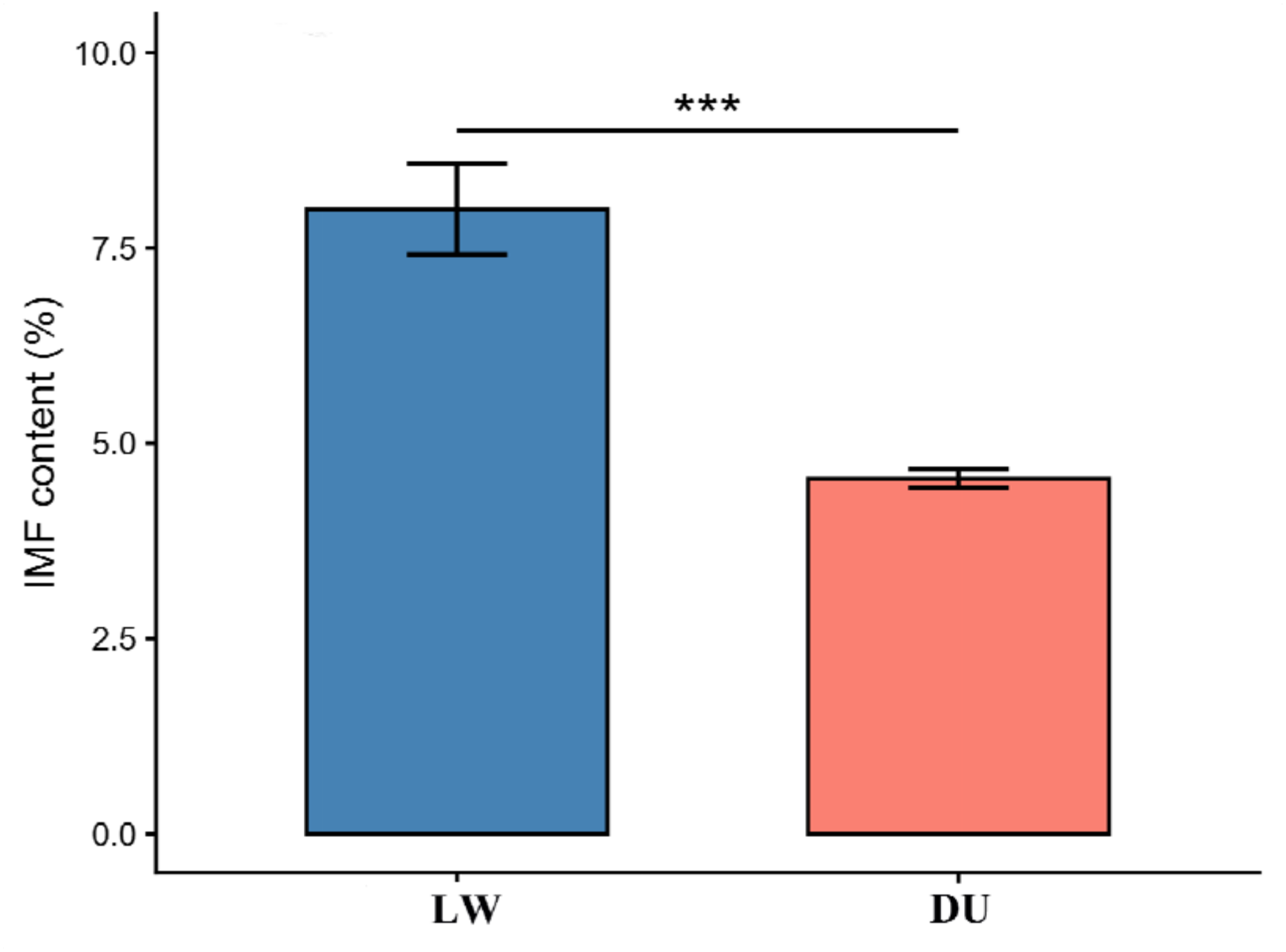
Comparison of IMF content between LW and DU pigs. Data are presented as mean ± SE. IMF content was significantly higher in LW pigs than in DU pigs (*\*\*\*P* < 0.001).

**Figure 2.**
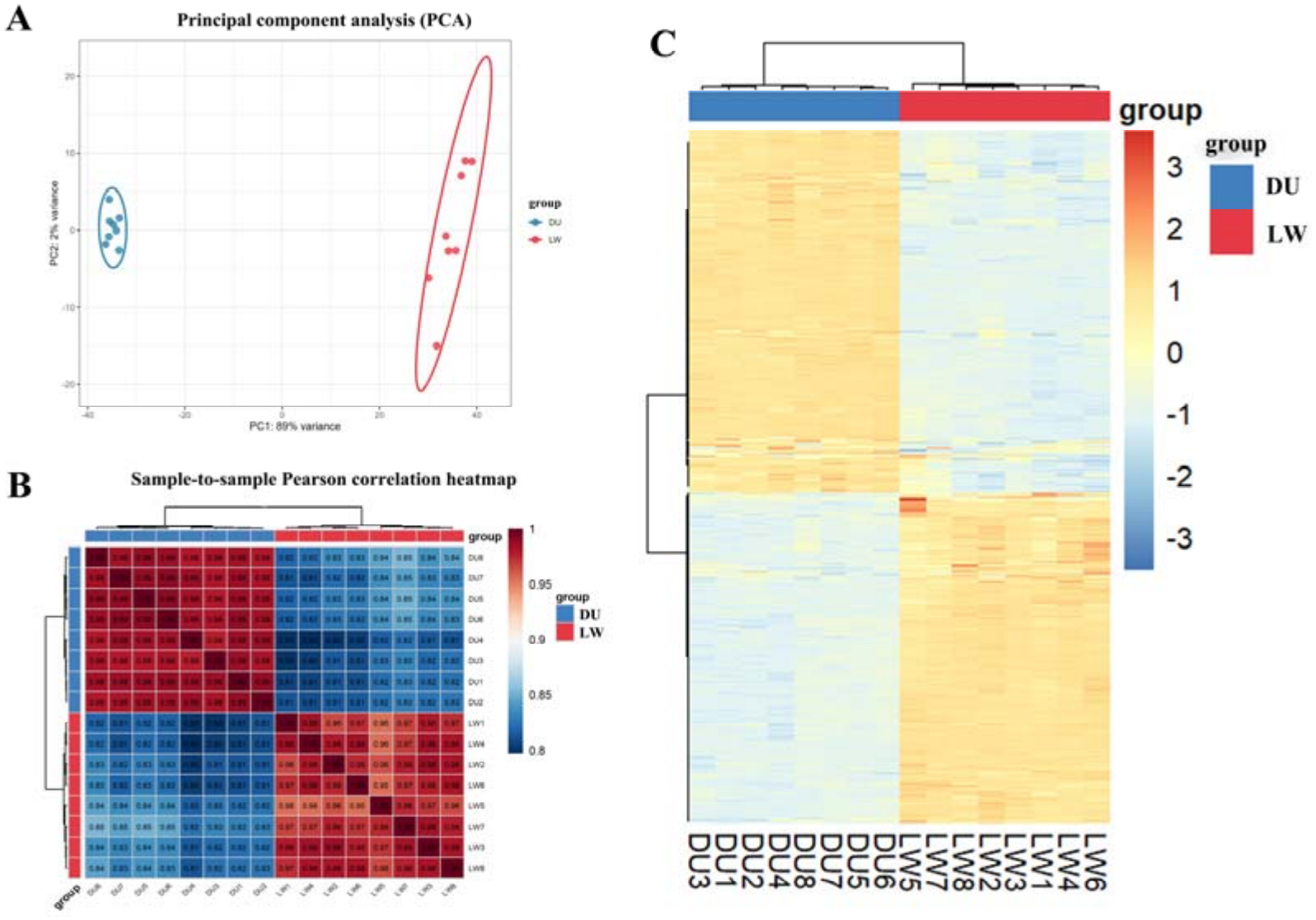
Global transcriptome clustering analysis. (A) Principal component analysis (PCA) of mRNA expression profiles; PC1 accounted for 89% of expression variance and fully separated the two breeds. (B) Pearson correlation heatmap of the samples. (C) Hierarchical clustering heatmap of the top 1000 highly variable genes. Red indicates the LW pigs, and blue indicates the DU pigs.

### Quality control of sample sequencing data

Unified quality control analysis was applied to the whole-transcriptome sequencing data, with low-quality raw reads filtered out to yield clean reads. In the DU group, a small proportion of low-quality reads and adapter sequences were removed, and the filtering ratio remained within the normal range, whereas data loss in the LW group was minimal. Q20 values of clean reads exceeded 96% and Q30 values exceeded 92% across all samples, confirming the reliable base quality of the sequencing data (Table 1). The mapping rate to the pig reference genome was above 92% for every sample and surpassed 96% in LW group, reflecting favorable RNA integrity and low levels of exogenous contamination.

**Table 1.**
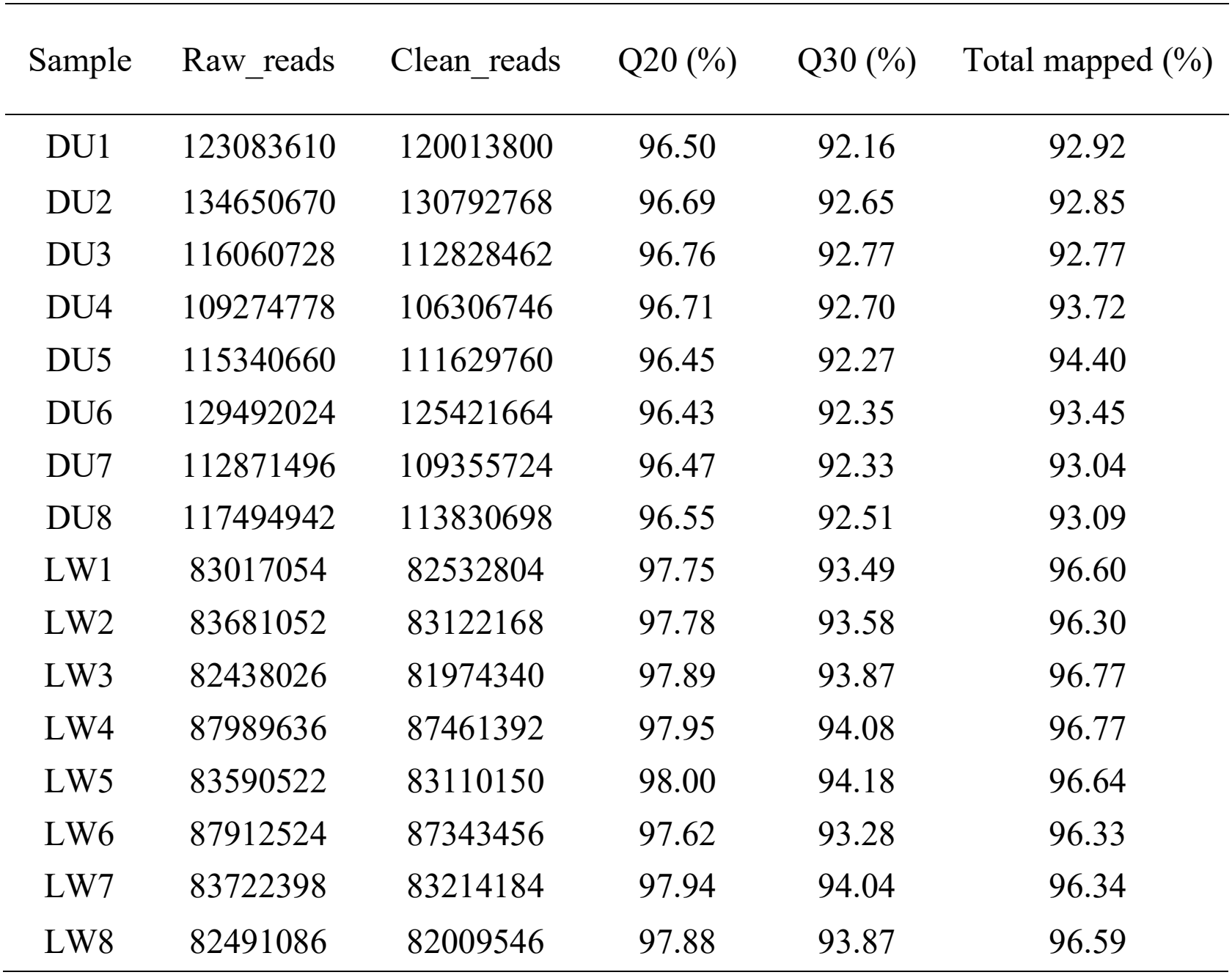
Quality control statistics for sequencing data from muscle of LW and DU pigs.

| Sample | Raw_reads | Clean_reads | Q20 (%) | Q30 (%) | Total mapped (%) |
|---|---|---|---|---|---|
| DU1 | 123083610 | 120013800 | 96.50 | 92.16 | 92.92 |
| DU2 | 134650670 | 130792768 | 96.69 | 92.65 | 92.85 |
| DU3 | 116060728 | 112828462 | 96.76 | 92.77 | 92.77 |
| DU4 | 109274778 | 106306746 | 96.71 | 92.70 | 93.72 |
| DU5 | 115340660 | 111629760 | 96.45 | 92.27 | 94.40 |
| DU6 | 129492024 | 125421664 | 96.43 | 92.35 | 93.45 |
| DU7 | 112871496 | 109355724 | 96.47 | 92.33 | 93.04 |
| DU8 | 117494942 | 113830698 | 96.55 | 92.51 | 93.09 |
| LW1 | 83017054 | 82532804 | 97.75 | 93.49 | 96.60 |
| LW2 | 83681052 | 83122168 | 97.78 | 93.58 | 96.30 |
| LW3 | 82438026 | 81974340 | 97.89 | 93.87 | 96.77 |
| LW4 | 87989636 | 87461392 | 97.95 | 94.08 | 96.77 |
| LW5 | 83590522 | 83110150 | 98.00 | 94.18 | 96.64 |
| LW6 | 87912524 | 87343456 | 97.62 | 93.28 | 96.33 |
| LW7 | 83722398 | 83214184 | 97.94 | 94.04 | 96.34 |
| LW8 | 82491086 | 82009546 | 97.88 | 93.87 | 96.59 |

### Principal component and clustering analysis of transcriptomic samples

Global transcriptome clustering of the samples was validated based on the normalized mRNA expression matrix following variance stabilizing transformation. PCA demonstrated that PC1 and PC2 explained 89% and 2% of expression variance, respectively. Samples from the DU pig and the LW pig were completely separated along the first principal component, with no individual overlap, indicating that inter-breed transcriptomic differences represented the predominant source of expression variation. Hierarchical clustering heatmap analysis based on the top 1000 highly variable mRNAs unsupervisedly classified the samples into two major clusters, DU and LW, revealing a remarkable polarization in global gene expression patterns between the two groups. Pearson correlation analysis demonstrated that intra-group correlation coefficients among biological replicates all exceeded 0.96, with the maximum correlation within the DU group reaching 0.98–1.00, thereby confirming high reproducibility. In contrast, inter-group correlation coefficients ranged only from 0.82 to 0.87, reflecting prominent transcriptional differences between the two breeds. Collectively, the results of sample clustering, PCA, and correlation analysis verified reliable intra-group repeatability. The mRNA transcriptome of the *longissimus dorsi* muscle exhibited global transcriptional remodeling between DU and LW pigs, confirming that the grouping difference was authentic and statistically robust.

### Identification of DE lncRNAs, miRNAs and mRNAs

Volcano plots and hierarchical clustering heatmaps were employed to intuitively visualize the number of differential molecules, the magnitude of expression fluctuation, and global expression patterns. The volcano plot displaying 6,913 DE mRNAs that were identified using edgeR following the removal of lowly expressed genes (Figure 3A). Among these genes, 3,812 were significantly upregulated and 3,101 were significantly downregulated in the high-IMF LW pig relative to the DU pig. Lowly expressed lncRNAs with raw read counts less than 10 in eight or more samples were pre-excluded. The remaining 135 quantifiable lncRNAs were subjected to differential testing, which ultimately yielded 63 DE lncRNAs, comprising 40 upregulated and 23 downregulated transcripts in the LW pig (Figure 3B). The overall change was dominated by lncRNA upregulation in LW pigs. Two lncRNAs displayed extremely high fold changes and highly significant statistical differences, and were therefore regarded as key candidate molecules for the regulation of fat deposition. A total of 148 DE miRNAs were screened from 267 effectively expressed miRNAs, of which 84 were upregulated and 64 were downregulated in the LW pig (Figure 3C). Unsupervised hierarchical clustering heatmaps for the three RNA types were constructed based on the VST-normalized expression matrix of these differential molecules (Figure 3D–F).

**Figure 3.**
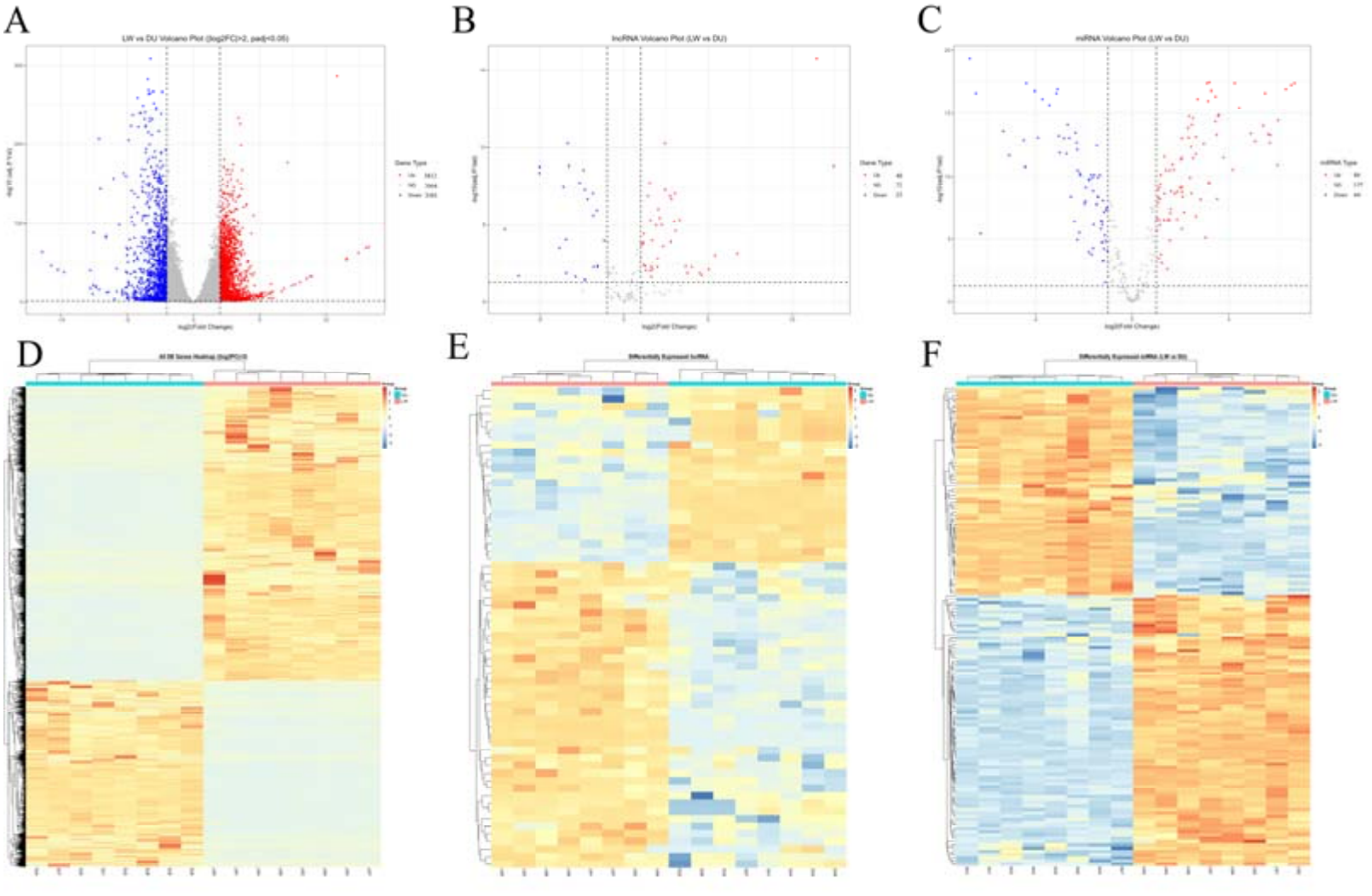
Identification of DE RNAs. (A–C) Volcano plots of differential expression analysis for mRNA, lncRNA, and miRNA between the LW group and DU group. (D–F) Hierarchical clustering heatmaps of DE mRNA, lncRNA, and miRNA.

### Target Gene Prediction of miRNAs and lncRNAs and Identification of ceRNA Candidates

To systematically screen key regulatory target genes, target gene prediction was first conducted for 147 DE miRNAs. Three prediction tools—TargetScan, RNAhybrid, and miRanda—yielded 15,829, 16,881, and 13,614 target genes, respectively. These predictions were then intersected with DE genes, ultimately producing 4,850 shared genes (Figure 4A).

**Figure 4.**
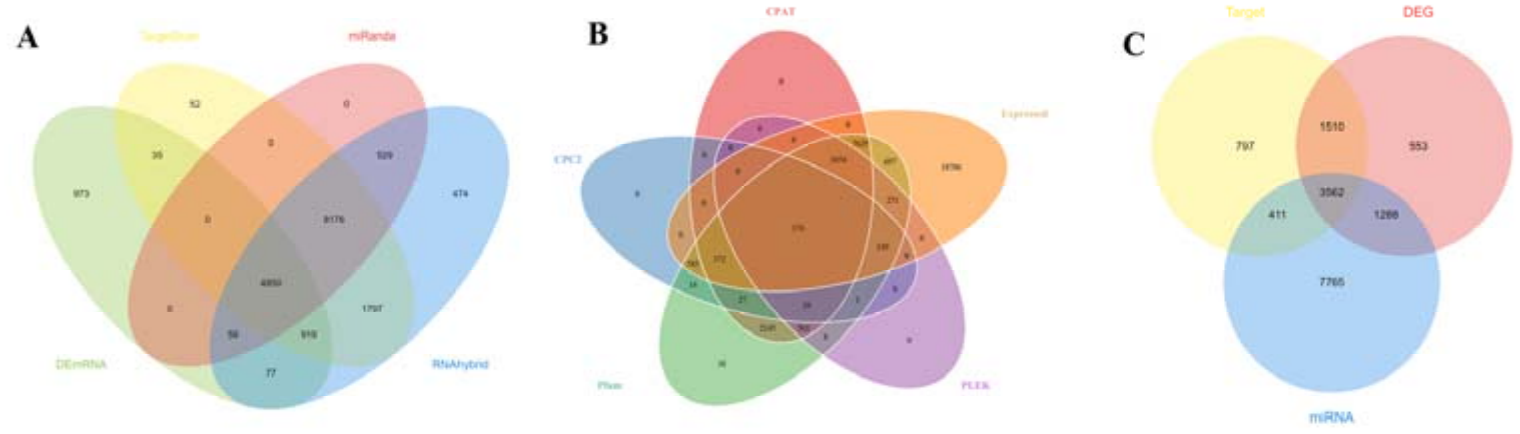
Prediction of miRNA and lncRNA target genes and identification of ceRNA candidate genes. (A) Intersection between predicted miRNA target genes and DE genes. (B) Identification and expression screening of lncRNAs. (C) Identification of ceRNA candidate genes.

Subsequently, lncRNA identification and expression screening were performed on the transcripts. Four tools—CPC2, CPAT, PLEK, and Pfam—identified 35,464, 16,446, 61,147, and 15,660 transcripts, respectively, which corresponded to 12,574, 1,332, 14,315, and 2,810 lncRNA gene IDs after conversion. By intersecting these gene IDs with the lncRNA expression matrix containing 30,217 transcripts, 176 lncRNAs with expression signals were ultimately identified (Figure 4B).

On this basis, lncRNA target gene prediction was further conducted in RStudio. A total of 192 *cis*-target genes were identified by searching the 100 kb upstream and downstream regions of lncRNAs, and correlation analysis yielded 6,132 *trans*-target genes (6,280 in union). Finally, after integrating the miRNA and lncRNA target gene sets and re-intersecting them with DE genes, 3,562 shared genes were obtained (Figure 4C), thereby providing a candidate gene set for the subsequent construction of a ceRNA regulatory network.

### Enrichment analysis of DE lncRNAs, miRNAs and mRNAs

The mRNA network (Figure 5A) identified 10 modules, mainly involving lipid metabolism, protein modification, lysosome function, and signal transduction. The Golgi apparatus module contained the largest number of genes (1300) and shared extensive genes with post-translational protein modification (590), PI3K-Akt signaling pathway (431), and lipid metabolic process (698). The PI3K-Akt signaling pathway module (431 genes) was closely connected with multiple metabolic modules.

**Figure 5.**
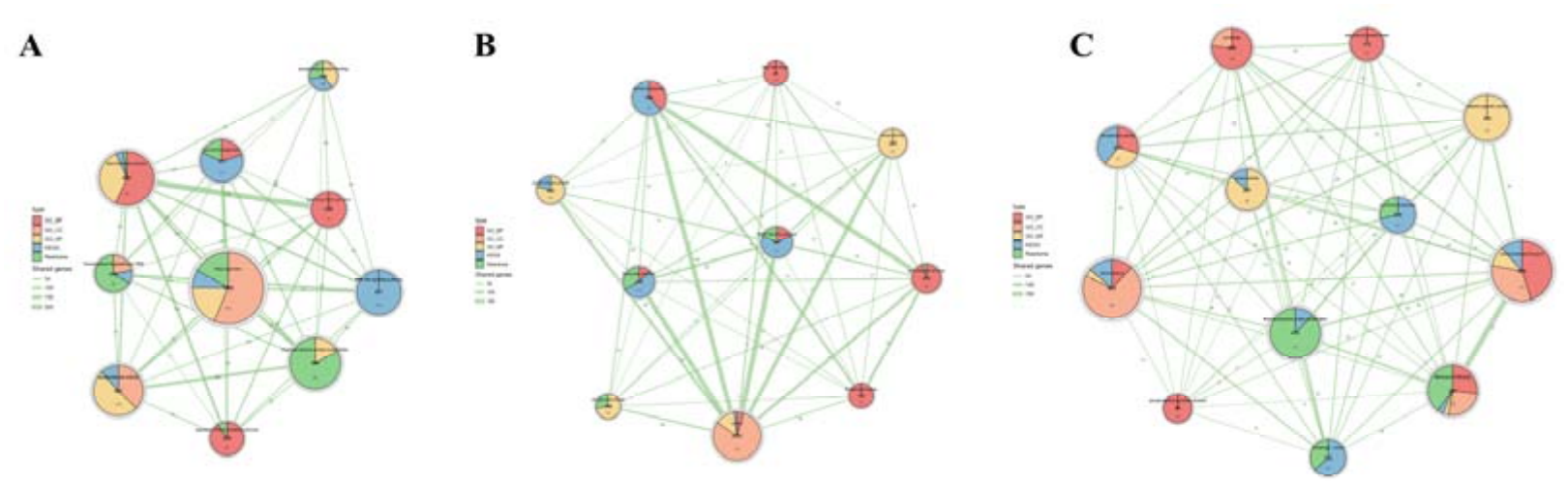
Modular networks of functional enrichment for mRNA (A), lncRNA (B), and miRNA (C). Nodes represent functional modules; node size is proportional to the total number of genes in the module; pie charts show the proportion of genes from different databases (red: GO_BP; light orange: GO_CC; yellow: GO_MF; blue: KEGG; green: Reactome). Edges indicate the number of shared genes between modules, with edge width proportional to the number of shared genes. The number in the center of each node is the total gene count, and the number in parentheses is the number of enriched terms. Numbers on edges represent shared genes between modules.

The lncRNA network (Figure 5B) identified 10 modules, mainly involving cytoplasmic localization, metabolism, and signal transduction. The cytosol module contained the largest number of genes (2022) and shared extensive genes with MAPK signaling pathway (397), Salmonella infection (415), metabolic pathways (569), and lipid metabolic process (299). The cytosol module showed the strongest connection with MAPK signaling pathway and Salmonella infection, suggesting a central role for lncRNAs in cytoplasmic signaling and metabolic regulation.

The miRNA network (Figure 5C) identified 12 modules, mainly involving vesicle transport, mitochondrial function, autophagy, protein modification, and enzyme activity regulation. The vesicle-mediated transport module contained the largest number of genes (679), followed by the mitochondrion module (613) and post-translational protein modification module (217). The highest number of shared genes was observed between mitochondrion and vesicle-mediated transport (195), suggesting a strong functional link.

Overall, the functional enrichment of mRNA, lncRNA, and miRNA all involve metabolism, signal transduction, protein modification, and autophagy, but with different emphases: mRNA is more associated with lipid metabolism, Golgi apparatus, and PI3K-Akt signaling; lncRNA with cytoplasmic localization, transcriptional regulation, and MAPK signaling; and miRNA with vesicle transport, mitochondrial function, and autophagy.

### Weighted gene co-expression network analysis (WGCNA)

Only the mRNA dataset satisfied the sample and gene number requirements for WGCNA, whereas lncRNAs and miRNAs were precluded from constructing robust and reliable WGCNA co-expression networks due to the insufficient number of effectively detected genes. LW pigs exhibited markedly higher IMF content than DU pigs with extremely significant differences (Figure 1), confirming prominent phenotypic divergence in IMF deposition between the two breeds. A weighted co-expression network was constructed for mRNAs, and 26 gene co-expression modules were ultimately partitioned using the dynamic tree cut algorithm (Figure 6A).

**Figure 6.**
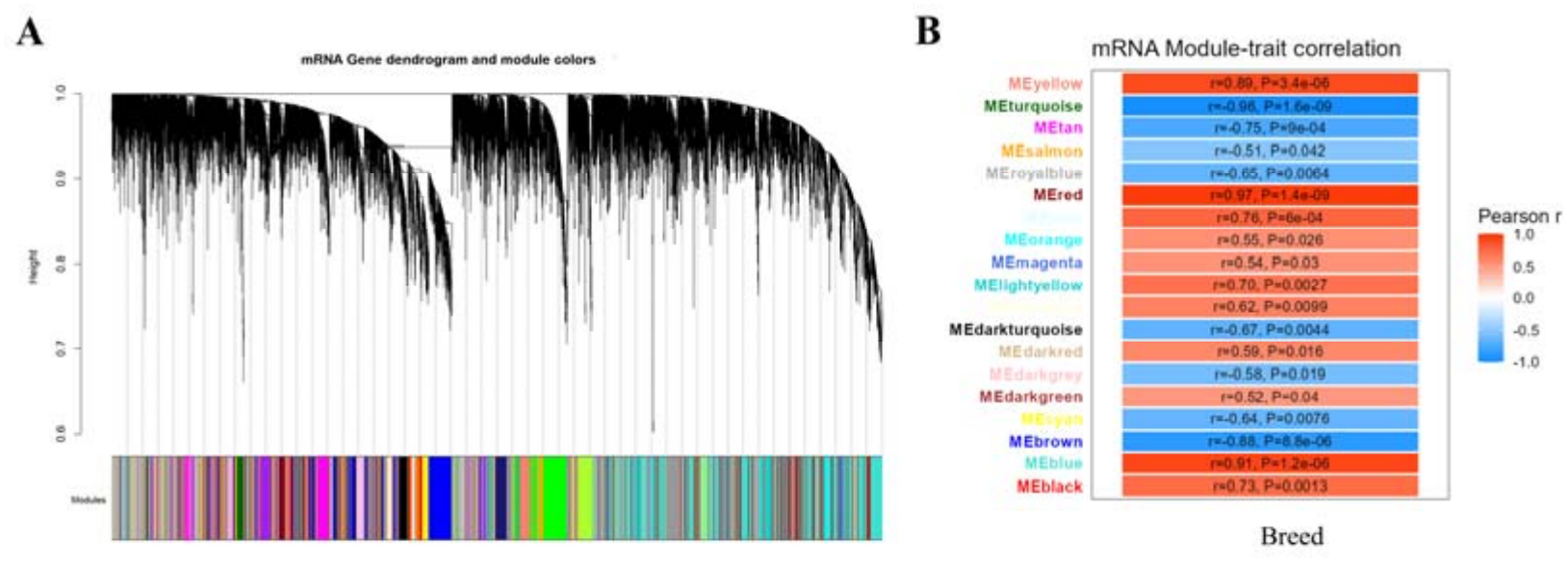
WGCNA-based mRNA co-expression network analysis. (A) Hierarchical clustering dendrogram of mRNA genes and module color assignment. The different color bars beneath the dendrogram represent distinct gene co-expression modules partitioned by the dynamic tree cut method. (B) Module-trait association heatmap. The plot displays the Pearson correlation coefficients and their statistical significance between each gene co-expression module (rows) and the target trait (pig breed). In the color scale on the right, red represents positive correlation, whereas blue represents negative correlation. The values within each square represent the correlation coefficient and the corresponding *P*-value, respectively.

Correlation analysis between module eigengenes and breed grouping revealed that 19 modules were significantly correlated with breed (*P* < 0.05; Figure 6B). Among them, three red-coded modules presented strong positive correlations with the LW genetic background: the MEred module had the highest positive correlation (r = 0.97, *P* = 1.4e-09), followed by MEblue (r = 0.91, *P* = 1.2e-06) and MEyellow (r = 0.89, *P* = 3.4e-06). MEblack and MEtan also displayed strong positive associations. In contrast, the MEturquoise module exhibited the most prominent negative correlation with breed (r = -0.96, *P* = 1.6e-09). Considering the large IMF phenotypic gap between the two breeds, co-expressed genes within these breed-associated modules serve as promising core candidates for intramuscular fat deposition regulation.

### Integration of WGCNA and ceRNA network analysis to identify key regulatory pathways for fat traits

Based on the WGCNA fat trait-associated co-expression modules, molecular interactions among lncRNAs, mRNAs, and miRNAs were predicted, and a global lncRNA–miRNA–mRNA ceRNA regulatory network was successfully constructed (Figure 7A). According to node connectivity, core mRNAs with the highest connectivity within the network were screened, and their upstream and downstream interacting molecules were extracted to construct a local regulatory subnetwork, intuitively displaying the refined competitive regulatory pattern of lncRNA-miRNA-mRNA mediated by hub mRNAs. In addition, intersection with candidate genes identified 29 key genes, yielding 12 lncRNA-miRNA pairs, 61 lncRNA-mRNA pairs, and 46 miRNA-mRNA pairs. Subsequently, the ceRNA regulatory networks with high correlation were selected for further discussion. This analysis led to the identification of the high-confidence ceRNA regulatory axes MSTRG.17683–ssc-miR-331-3p/ssc-miR-361-5p–*ARL1* and MSTRG.6533–ssc-miR-532-5p–*EHD1/VPS28* (Figure 7B).

**Figure 7.**
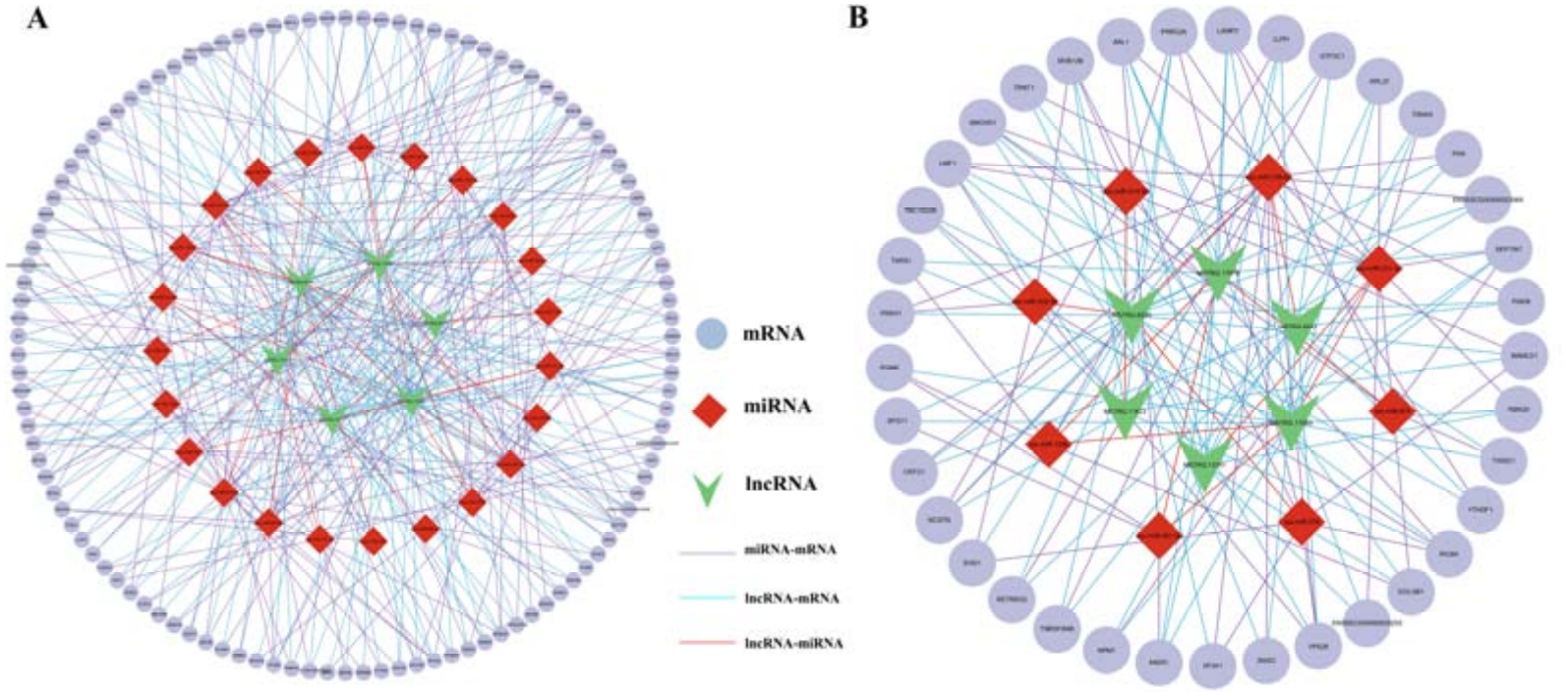
ceRNA regulatory networks of DE RNAs. (A) Global lncRNA–miRNA–mRNA ceRNA regulatory network constructed based on WGCNA module grouping. (B) High-confidence lncRNA–miRNA–mRNA ceRNA regulatory network constructed based on WGCNA module grouping.

## Discussion

The LW pig is a valuable indigenous fat-type pig breed in China and displays a substantially higher capacity for IMF deposition in the *longissimus dorsi* muscle than commercial lean-type DU pigs. This striking breed difference in IMF phenotype provides an ideal natural contrasting model for dissecting the genetic and transcriptional regulatory mechanisms that underlie IMF deposition in pigs [22]. IMF is a major determinant of pork tenderness, juiciness, and flavor quality. Its deposition reflects a dynamic equilibrium among multiple biological processes, including the proliferation and differentiation of intramuscular preadipocytes, fatty acid synthesis, lipid droplet storage, and lipolysis and oxidation, and is finely controlled by genetic background, energy-sensing pathways, and a multilayered transcriptional network composed of both coding and non-coding RNAs [23]. Despite this complexity, previous transcriptomic studies of pig IMF have mostly been restricted on high- and low-IMF individuals within a single breed and have generally focused only one RNA category, such as mRNA, lncRNA, or miRNA. As a result, integrated cross-breed and multi-transcriptome analyses remain lacking. To address this gap, we performed a uniformly standardized reanalysis of RNA-seq data from the *longissimus dorsi* muscle of LW and DU pigs. By integrating functional enrichment of DE genes, WGCNA co-expression network analysis, and ceRNA interaction prediction, we dissected the molecular regulatory logic underlying IMF phenotypic divergence between the two breeds at the transcriptome level.

PCA and hierarchical clustering consistently demonstrated that breed genetic background was the predominant driver of transcriptome expression variation in skeletal muscle between the two breeds [24]. Although our analysis examined global transcriptional differences, IMF content is one of the major divergent traits between the two breeds [25]; we therefore focused on dissecting the differential molecules and regulatory networks associated with lipid metabolism and IMF. A large number of DE mRNAs, lncRNAs, and miRNAs were identified between the two breeds. The target genes were significantly enriched in lipid metabolism, mTOR/AMPK, and insulin signaling pathways, suggesting that these pathways are core candidate pathways underlying IMF divergence [26]. The enrichment networks revealed a division of labor among the three transcript types (Figure 5). mRNAs centered on the Golgi apparatus, lipid metabolism, and PI3K-Akt signaling, supporting protein processing and lipid synthesis. The lncRNA network was dominated by the cytosol module, sharing extensive genes with MAPK signaling and metabolic pathways (including lipid metabolism), suggesting a role in coordinating cytoplasmic signaling and metabolic regulation. miRNAs were enriched in vesicle transport, mitochondrion, and autophagy, reflecting organelle homeostasis and autophagic flux. This division matches breed-specific metabolism: mRNA lipid synthesis aligns with LW pigs, while miRNA mitochondrial and autophagic bias reflects DU pigs. These findings suggest coordinated RNA regulation of IMF divergence.

Given the limited number of effectively expressed transcripts, the lncRNA and miRNA datasets did not allow the construction of robust WGCNA networks [27]. Therefore, a co-expression network was constructed based solely on mRNAs, yielding 26 modules, 19 of which were significantly correlated with breed traits. Based on the fat trait-associated modules, we integrated target prediction with multiple correlation screening and constructed a key lncRNA–miRNA–mRNA ceRNA competing regulatory networks, which serve as an important molecular basis mediating the divergence in skeletal muscle lipid homeostasis between LW and DU pigs. The core axes were MSTRG.17683–ssc-miR-331-3p/ssc-miR-361-5p–*ARL1* and MSTRG.6533–ssc-miR-532-5p–*EHD1/VPS28*. GO enrichment analysis revealed that *ARL1*, *EHD1*, and *VPS28* were mainly enriched in regulation of metabolic process and cellular localization, suggesting that they are not canonical catalytic enzymes in fatty acid synthesis or lipolysis pathways, but instead indirectly participate in skeletal muscle lipid metabolism through subcellular localization events such as vesicular transport, intracellular cargo sorting, and protein homeostasis regulation.

In the MSTRG.17683–ssc-miR-331-3p/ssc-miR-361-5p–*ARL1* axis, MSTRG.17683 acts as an endogenous competing RNA sponge that simultaneously binds and sequester ssc-miR-331-3p and ssc-miR-361-5p, thereby alleviating the post-transcriptional repression of *ARL1* by these two miRNAs. *ARL1* is a small GTPase localized to the *trans*-Golgi and a key vesicle regulatory molecule within the cellular localization functional category. It participates in lipid droplet development via the *ARFRP1*–*ARL1*–Golgin–Rab transport system and regulates cellular uptake of circulating triglycerides, thereby indirectly affecting lipid metabolism [28]. Functional studies in porcine preadipocytes have showed that ssc-miR-331-3p exhibits dual biological activity, inhibiting preadipocyte proliferation while targeting the citrate–pyruvate cycle pathway to promote preadipocyte differentiation and fatty acid synthesis [29]. In lipid metabolism, the function of miR-361-5p is markedly tissue-specific: in mouse liver, obesity-induced upregulation of miR-361-5p promotes hepatic triglyceride accumulation by targeting Sirt1, thereby exacerbating fatty liver [30]. The expression patterns of molecules in this axis differed markedly between the two breeds. In LW pig skeletal muscle, altered MSTRG.17683 expression consumes intracellular ssc-miR-331-3p and ssc-miR-361-5p, which, on the one hand, attenuates the inhibition of fatty acid synthesis by ssc-miR-361-5p and, on the other hand, releases ARL1, leading to its upregulated expression and enhancing skeletal muscle uptake of exogenous triglycerides. However, because ssc-miR-331-3p itself also has pro-differentiation activity, the ultimate biological output of this axis is the result of the combined and competing effects of multiple regulatory actions. In DU pig skeletal muscle, MSTRG.17683 expression is relatively low, and the intracellular free pools of the two miRNAs remain highly abundant, jointly regulating *ARL1* expression and thereby altering the lipid uptake capacity of skeletal muscle.

The other ceRNA axis, MSTRG.6533–ssc-miR-532-5p–*EHD1/VPS28*, reflects a more complex molecular counterbalance. MSTRG.6533 acts as a ceRNA sponge that competitively adsorbs ssc-miR-532-5p, thereby simultaneously regulating the downstream targets *EHD1* and *VPS28*, both of which are likewise enriched in regulation of metabolic process and cellular localization. *EHD1* encodes a membrane-remodeling protein involved in endocytic vesicle recycling and mediates endosomal tubular membrane fission and receptor recycling; transcriptomic evidence suggests that its elevated expression is associated with adipocyte hypertrophy and lipid accumulation [31]. *VPS28* is a core component of the ESCRT-I complex and is responsible for cargo sorting in multivesicular bodies; it regulates the stability of key lipid metabolism proteins such as *CD36* and *ADFP* through ubiquitin–proteasome- and lysosome-mediated protein degradation, and downregulation of *VPS28* promotes cellular triglyceride synthesis [32]. Previous studies on human subcutaneous adipose tissue suggested that miR-532-5p participates in the maintenance of adipose tissue homeostasis, and that high expression of miR-532-5p inhibits the key adipogenic gene *LIPIN1*, impairing the capacity for adipocyte maturation [33]. However, in the porcine *longissimus dorsi* muscle examined in this study, the expression pattern of ssc-miR-532-5p was inconsistent with findings from human adipose tissue: total transcript abundance of ssc-miR-532-5p was significantly higher in LW pigs and lower in DU pigs, suggesting that the expression regulation of this miRNA is species- and tissue-dependent. In light of the ceRNA competition relationship, MSTRG.6533 maintains relatively high expression in DU pig *longissimus dorsi* muscle. On the one hand, the basal abundance of total ssc-miR-532-5p transcripts is low in this breed; on the other hand, MSTRG.6533 can act as an RNA sponge to further sequester a portion of the miRNA, thereby maintaining intracellular free ssc-miR-532-5p with target-inhibitory activity at a low level and safeguarding the basal expression of *EHD1* and *VPS28*. In LW pigs, MSTRG.6533 expression is downregulated, weakening the adsorption capacity of the lncRNA sponge; combined with the inherently high total transcript abundance of ssc-miR-532-5p in this breed, this ultimately leads to massive accumulation of intracellular free functional ssc-miR-532-5p, which on the one hand inhibits *EHD1* and on the other hand reduces *VPS28* expression, while the decline in *VPS28* in turn promotes triglyceride synthesis, such that two opposing effects coexist simultaneously.

Together with the GO enrichment results, this further explains the complex phenotype of the two ceRNA axes: *ARL1*, *EHD1*, and *VPS28* are all metabolic regulatory factors rather than enzymes that directly catalyze lipid metabolism, and they act on lipid homeostasis mainly through indirect mechanisms such as cellular localization, vesicle sorting, and protein degradation. Therefore, within a single ceRNA pathway, molecular effects in opposite directions can coexist, making it difficult to simply define the entire network as unidirectionally promoting or inhibiting IMF deposition [34]. The phenotypic divergence in IMF between LW and DU pigs is not the result of unidirectional activation of a single ceRNA pathway, but rather the overall transcriptional output formed by the mutual cancellation and superposition of multiple molecular effects across multiple ceRNA networks. Combined with the KEGG enrichment results, the ceRNA network also crosstalks with the mTOR–AMPK–insulin energy-sensing pathway; non-coding RNAs participate in energy signal transduction by regulating the aforementioned vesicle- and metabolism-related target genes, further amplifying the lipid metabolism phenotypic differences between the two breeds.

## Conclusion

Through integrated multi-transcriptome analysis, this study identified two ceRNA competing networks involved in the regulation of lipid homeostasis between pig breeds, revealing the complex molecular interplay underlying skeletal muscle lipid regulation in LW and DU pigs. These findings provide candidate non-coding RNAs and protein-coding gene resources for dissecting the germplasm traits of indigenous Chinese pig breeds and for molecular marker-assisted selection for improving pig quality traits.

## Declarations

### Ethics approval and consent to participate

The animal study was reviewed and approved by the Animal Ethics Committee of Shandong Agricultural University, China, and performed in accordance with the Committee’s guidelines and regulations (SDAUA-2023-157).

### Consent for publication

Not applicable

### Data availability

The data are available from the corresponding author upon request.

## Acknowledgements

We thank Lixia Ma (Shandong Vocational Animal Science and Veterinary College) and Lixue Wang (Shandong Agricultural University) for helpful discussions and insights regarding the use of RNA-seq data to identify non-coding regions.

## Authors’ contributions

WC conceived and designed the study. CW and JW collected the experimental data. CZ, YL and LS analyzed the data and provided interpretations. CZ drafted the manuscript. WC and YZ conducted a critical review and revision of the manuscript.

